# CodonSage: Translation- and stability-aware modeling of coding sequences via codon-protein representation disentanglement

**DOI:** 10.64898/2026.12.26.776846

**Authors:** Yizhou Yang, Jianye Guo, Jia Si, Yuanfang Chen, Shidan Wang, Ming Xu

**Affiliations:** Department of Science and Technology Innovation, Jiangsu Provincial Center for Disease Control and Prevention, Nanjing, China; Jiangsu Provincial Engineering Research Center of Health Emergency, Nanjing, China; Jiangsu Provincial Engineering Research Center for Disease X Organ-on-a-Chip, Nanjing, China

## Abstract

The degeneracy of the genetic code creates a vast space of synonymous coding sequences that encode the same protein but differ substantially in translation and mRNA stability, enabling the sequence optimization for mRNA therapeutics. Conventional codon optimization methods use predefined proxies while they provide an indirect view and might fail to relate to real-world biological outcomes. Due to the limited experimentally characterized synonymous variants, the development of data-driven models for coding sequence design was largely constrained. Here, we present CodonSage, a sequence-based deep learning framework for predicting protein-to-mRNA ratio, translation efficiency, and mRNA stability directly from coding sequences. CodonSage uses separate representations of protein-associated and codon-dependent sequence information, enabling it to learn from gene-level measurements while capturing variation attributable to synonymous codon usage. Across held-out test sets, CodonSage achieved consistently strong predictive performance for all three tasks and outperformed or matched sequence-based baseline models. We further evaluated CodonSage on independent datasets of experimentally characterized synonymous coding sequences from multiple reporter systems. Predictions generalized to these previously unseen variants and showed significant associations with experimentally measured expression, translation, and stability phenotypes, with the codon-dependent component retaining predictive information across several datasets. These results demonstrate that sequence-to-phenotype relationships learned from naturally occurring coding sequences can inform the functional evaluation of previously uncharacterized synonymous variants. CodonSage provides a framework for data-driven coding sequence assessment and may facilitate the development of predictive approaches for codon optimization and mRNA therapeutics.

## Introduction

Messenger RNA (mRNA) therapeutics, including mRNA vaccines and medicines, have emerged as a versatile approach for rapidly producing antigens and therapeutic proteins^1–3^. Their pharmacological activity depends on not only the encoded protein, but also on the intrinsic properties of mRNA that influence its expression and persistence^4–5^. Limited mRNA stability and inefficient protein expression remain apparent obstacles to the performance^6–7^. Improving these properties is therefore important for enhancing protein production, prolonging expression, and potentially reducing the dose required for mRNA vaccines and therapeutics^4–5, 7^. The degeneracy of the genetic code allows many synonymous coding sequences to encode the same amino acid sequence^8–9^. For a fixed antigen or therapeutic protein, these sequences can differ substantially in codon usage, Guanine-Cytosine (GC) content, local RNA structure, sequence motifs, and other features that affect translation and mRNA decay^5, 9^. Such degeneracy creates a large synonymous design space, rendering codon optimization a formidable search problem^8, 10^.

Conventional computational codon optimization strategies often rely on proxy objectives, such as matching host codon usage, increasing codon adaptation index (CAI), minimizing computed minimum free energy (MFE), controlling GC content or avoiding undesirable sequence motifs^8, 10–11^. Although these features provide useful design guidance, their relationship with biological outcomes is indirect and could be weak or even contrary to expectation^10, 12^. Therefore, optimizing these proxy metrics does not necessarily lead to improved protein expression^10^ or mRNA stability^8^. Learning of sequence-to-phenotype relationships directly offers an alternative but is largely constrained by the limited availability of experimentally measured synonymous coding sequence (CDS) variants. Existing datasets containing multiple CDSs encoding the same protein remain scarce, cover only a limited range of protein targets, predominantly readily measurable reporters like fluorescent proteins, and are also restricted to a narrow set of experimental systems, many of which are non-mammalian^13^. In contrast, much larger phenotype datasets are available across diverse genes, but typically contain CDSs encoding different proteins rather than synonymous variants. In these datasets, the variation of phenotypes reflects the combined effects from both proteins and codons. To leverage such data for codon optimization, explicitly separating protein- and codon-level contributions are therefore critical in providing a foundation for robust data-driven frameworks that could generalize to unseen synonymous CDSs.

Shared-private disentanglement provides a strategy for separating information shared across views, domains or conditions from source-specific features, and has been applied in multi-omics integration^14–17^ and single-cell studies^18–21^. Cross-gene data presents a natural setting for this strategy as sequence variation across genes simultaneously changes the encoded protein and the synonymous codon composition. We formulate the use of cross-gene measurements or synonymous CDS prediction as a disentanglement-and-transfer problem, where separate protein- and codon-specific variation allows codon-dependent signals to be learned across diverse genes and transferred to synonymous CDSs encoding the same protein.

To address this gap, we developed CodonSage, a multi-task contrastive deep learning model that targets experimentally measured properties of mRNA expression and stability, namely protein-to-mRNA ratio (PTR), translation efficiency (TE) and stability, directly from CDS. To overcome the scarcity of experimentally characterized synonymous variants for the same protein, CodonSage employs separate branches with contrastive learning to estimate protein- and codon-level contributions, enabling generalization to unseen synonymous CDSs. By learning directly from experimental measurements rather than predefined proxies, CodonSage provides a data-driven framework for evaluating the functional consequences of coding sequence variation. We evaluated its predictive performance on multiple datasets, including, the protein expression, translation-related readouts, and mRNA stability of green fluorescent protein (GFP), enhanced green fluorescent protein (eGFP), Nanoluc luciferase (Nluc), firefly luciferase (fLuc), and SARS-CoV-2 multi-epitope vaccine (MEV) in human HEK293T, HEK293, and HeLa cells, and benchmarked it against state-of-the-art approaches, demonstrating its generalizability in predicting sequence-to-phenotype relationships. To our best knowledge, CodonSage decomposed contributions of protein- and codon-level representation to translation- and stability-related properties with limited experimental data for the first time, offering a foundation for data-driven codon optimization and the development of mRNA therapeutics.

## Results

### Design of the CodonSage model

We designed Codon Sage as a multi-task deep learning model for predicting PTR, TE and mRNA stability with CDS sequence input only. Experimental measurements of synonymous coding variants are sparse, making it difficult to directly learn the effects of codon usage from large sets of matched synonymous sequences. We therefore further introduced auxiliary amino acid branch with contrastive learning to separately model variation associated with the encoded protein and synonymous codon usage (**Fig. 1**).

**Fig. 1.**
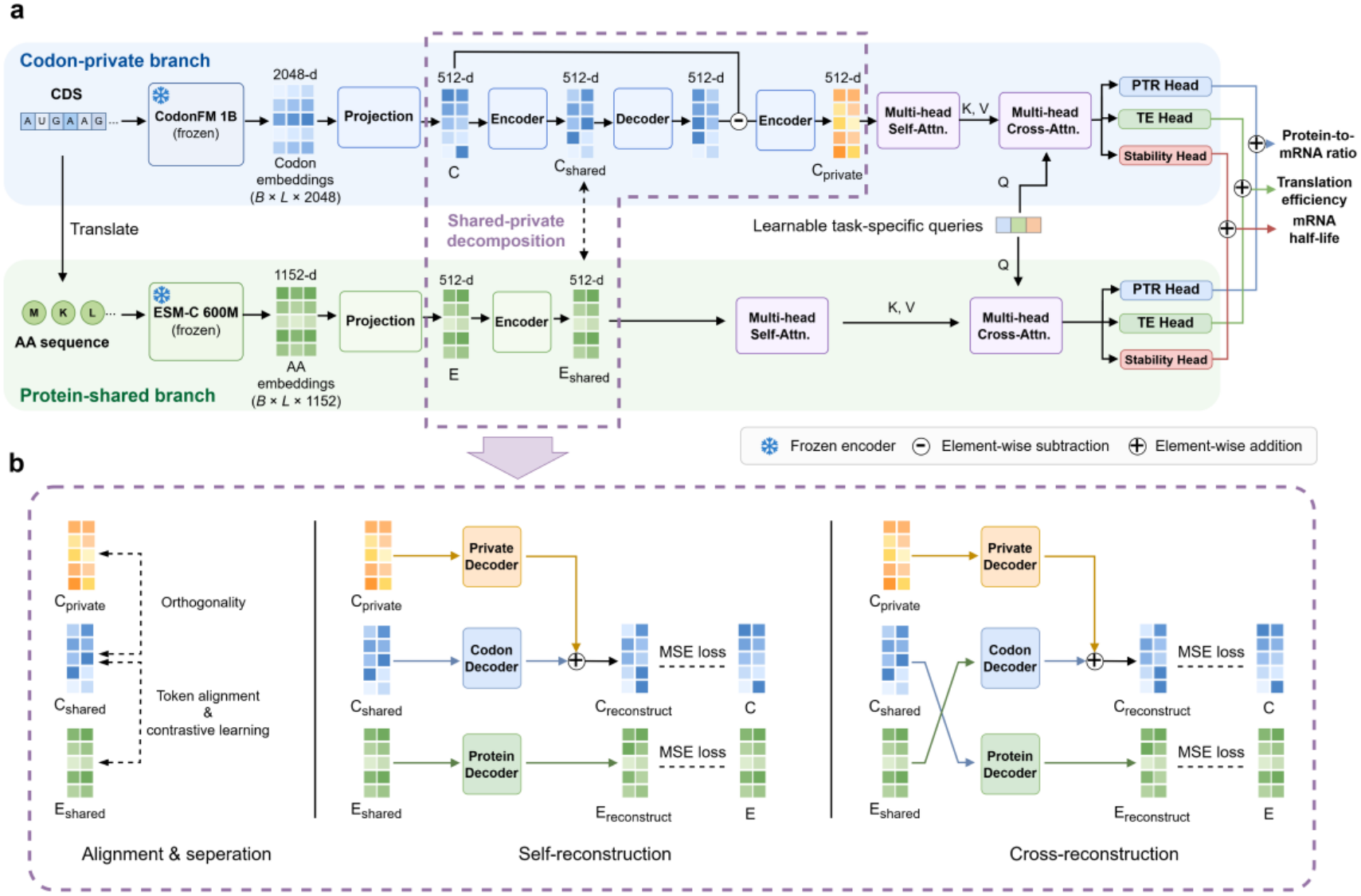
Overview and architecture of CodonSage. **(a)** CodonSage architecture. Cross-modality alignment separates shared protein-associated information from codon-associated representations. Task-specific tokens and cross-attention are then used to predict PTR, TE, and mRNA half-life, with contributions from the protein and codon branches combined for the final outputs. **(b)** Auxiliary training objectives for the shared-private disentangle module with token alignment and separation, self-reconstruction and cross-reconstruction.

CodonSage represented a single CDS input through two complementary branches. The original CDS was first encoded with CodonFM-1B^22^ to capture the information capturing both codon usage and protein sequence context, while the translated CDS was encoded with ESM-C 600M^23^ to capture the protein information. To disentangle protein-dependent effects from codon-specific effects, we designed the decomposition module to separate the CodonFM representation into *shared* and *private* components. The shared component was aligned with the EMS-C representation to extract protein information. After alignment, the shared component was removed from the CodonFM representation, yielding a codon-private component that captured CDS information beyond protein identity. The codon-private and protein-shared streams were then processed by self-attention and cross-attention modules seperately. A learnable task embedding token for each prediction task was attended to the private and shared streams to extract task-specific features for PTR, TE or stability. Each stream subsequently went into three task-specific prediction heads, and the predictions from codon-private and protein-shared streams were then summed with each task to produce the final output. Such additive design allowed CodonSage to model each phenotype as a combination of protein-associated and codon-associated component and utilize experimental datasets.

The multi-task formulation enabled CodonSage to jointly predict PTR, TE, and stability within a unified framework, providing complementary measures of different functional aspects of a CDS sequence. This capability established a basis for multi-objective codon optimization, where candidates can be evaluated and prioritized according to a combination of the three-task outputs.

### Cross-gene prediction on held-out test set

CodonSage learned to predict PTR from data across 29 human tissues^24^, TE prediction task from 320 paired Ribo-seq and RNA-seq samples^10^, and the stability prediction task from 1,343,346 human records of human species in Transcriptome Turnover Database (TTDB)^25^, totaling 24,812 deduplicated CDSs after quality control. (Methods Section **Data collection**). To evaluate its predictive performance, we assessed the model on the held-out test set separated from training data based on sequence clustering to avoid data leakage. On the held-out test set, CodonSage showed significant agreement on experimentally measured labels across all three tasks. For PTR prediction (*n* = 1,119), our model achieved a Pearson’s *r* = 0.632 (95% CI 0.598-0.665, *P* < 0.001) and a Spearman’s ρ = 0.649 (95% CI 0.613-0.684, *P* < 0.001); *r* = 0.376 (95% CI 0.312-0.441, *P* < 0.001) and ρ = 0.457 (95% CI, 0.407-0.506, *P* < 0.001) for TE prediction (*n* = 1,079); *r* = 0.382 (95% CI 0.339-0.427, *P* < 0.001) and ρ = 0.516 (95% CI 0.480-0.551, *P* < 0.001) and for mRNA stability prediction(*n* = 1,784). The results indicate that CodonSage captured both quantitative and relative ordering for experimental measurements across various proteins.

**Fig. 2.**
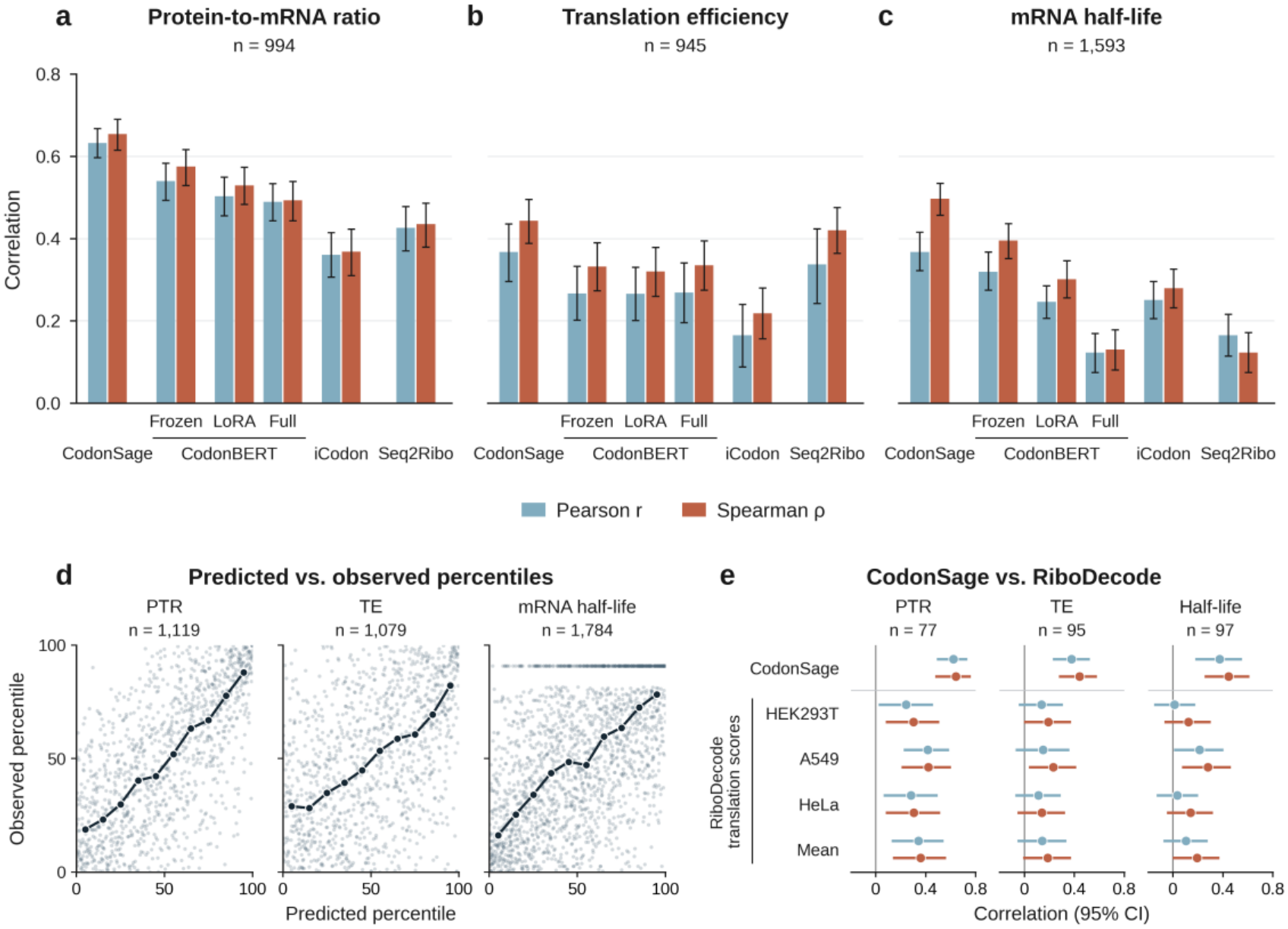
Benchmark of CodonSage on held-out test sets. **(a-c) Pearson and** Spearman correlations for PTR, TE, and mRNA stability prediction (n = 994, 945, 1,593) across CodonSage and sequence-based baselines on CDSs containing up to 1,022 codons. **(d)** Predicted and observed percentiles for CodonSage across the full held-out test set. **(e)** Comparison with pretrained RiboDecode predictions from HEK293T, A549, HeLa, on matched test-set subsets (n = 77, 95, 97 for PTR, TE, and mRNA stability). Bars indicate Spearman correlation coefficients, and error bars denote 95% percentile confidence intervals estimated from 10,000 paired sample-level bootstrap resamples. We next benchmarked CodonSage against state-of-the-art sequence-based models. The comparative models include iCodon^26^, Seq2Ribo^27^, and fine-tuned model based on CodonBERT^28^, which are adapted to our prediction tasks using frozen backbone (CodonBERT-Frozen), LoRA-based (CodonBERT-LoRA) and full fine-tune (CodonBERT-Full) strategies (Method Section **Model evaluation-Benchmarking and comparative methods**). For each task, the six models wrere compared on the same held-out test set up to 1,022 codons (Fig. 2a**-c**). CodonSage achieved both the highest Spearman and Pearson correlation for all three tasks, showing consistently competitive performance. CodonSage outperformed CodonBERT-Frozen for task PTR by 17.1% in Pearson correlation and 13.8% in Spearman correlation. Similar gains observed for task mRNA stability, with improvements of 15.1% in Pearson correlation and 25.7% in Spearman correlation. For TE prediction, the performance of CodonSage (*r* = 0.367, ρ = 0.443) was slightly higher than that of Seq2ribo (*r* = 0.337, ρ = 0.420) but not significant (*P* = 0.356 for *r* and 0.471 for ρ).

To compare with RiboDecode, we further filtered out test samples which overlapped with the training set used by RiboDecode (**Fig. 2e**). The mean correlations were calculated by averaging translation scores across HEK293T, A549, and HeLa cells for each CDS. CodonSage achieved a Pearson’s *r* = 0.621, 0.377, and 0.373, Spearman’s ρ = 0.641, 0.440, 0.445 for PTR, TE and mRNA stability respectively, while RiboDecode achieved a mean Pearson’s *r* = 0.341, 0.142, and 0.103, and mean Spearman’s ρ = 0.358, 0.187, and 0.193. These results demonstrate that CodonSage consistently achieved higher correlations with experimental measurements across all three outcomes on the shared test genes.

To further assess the ranking performance of CodonSage, we grouped CDSs in the full held-out test set into deciles based on the predicted scores for each task (**Fig. 2d**). The median observed percentile increased across predicted deciles for PTR, rising from the 18.8^th^ percentile in the lowest decile to the 88.0^th^ percentile in the highest. Similar trends were observed for TE and mRNA half-life, with median observed percentile from 29.0 to 82.3 and from 16.3 to 78.2, respectively. These results indicate that CodonSage exhibits ranking performance in all three tasks on CDSs across different genes.

### Generalization to external synonymous-variant datasets

Although the held-out test set demonstrated generalization to unseen genes, variation among these genes reflects differences in both protein context and CDS composition. We thus turned to external datasets containing experimentally characterized synonymous CDS variants, which provide a more direct evaluation of synonymous-sequence generalization by comparing different CDS sequences encoding the same protein. We assembled three synonymous-variant datasets from previous studies with human cells, and tested against all benchmark models (**Supplementary Fig. S1-S2**). These included the PERSIST-seq dataset from Leppek et al.^6^, the GEMORNA dataset from Zhang et al^29^. an eGFP synonymous-variant dataset from Bicknell et al.^9^, where the GEMORNA and Bicknell dataset we used the curated version distributed with ^30^Trias.

**Fig. 3.**
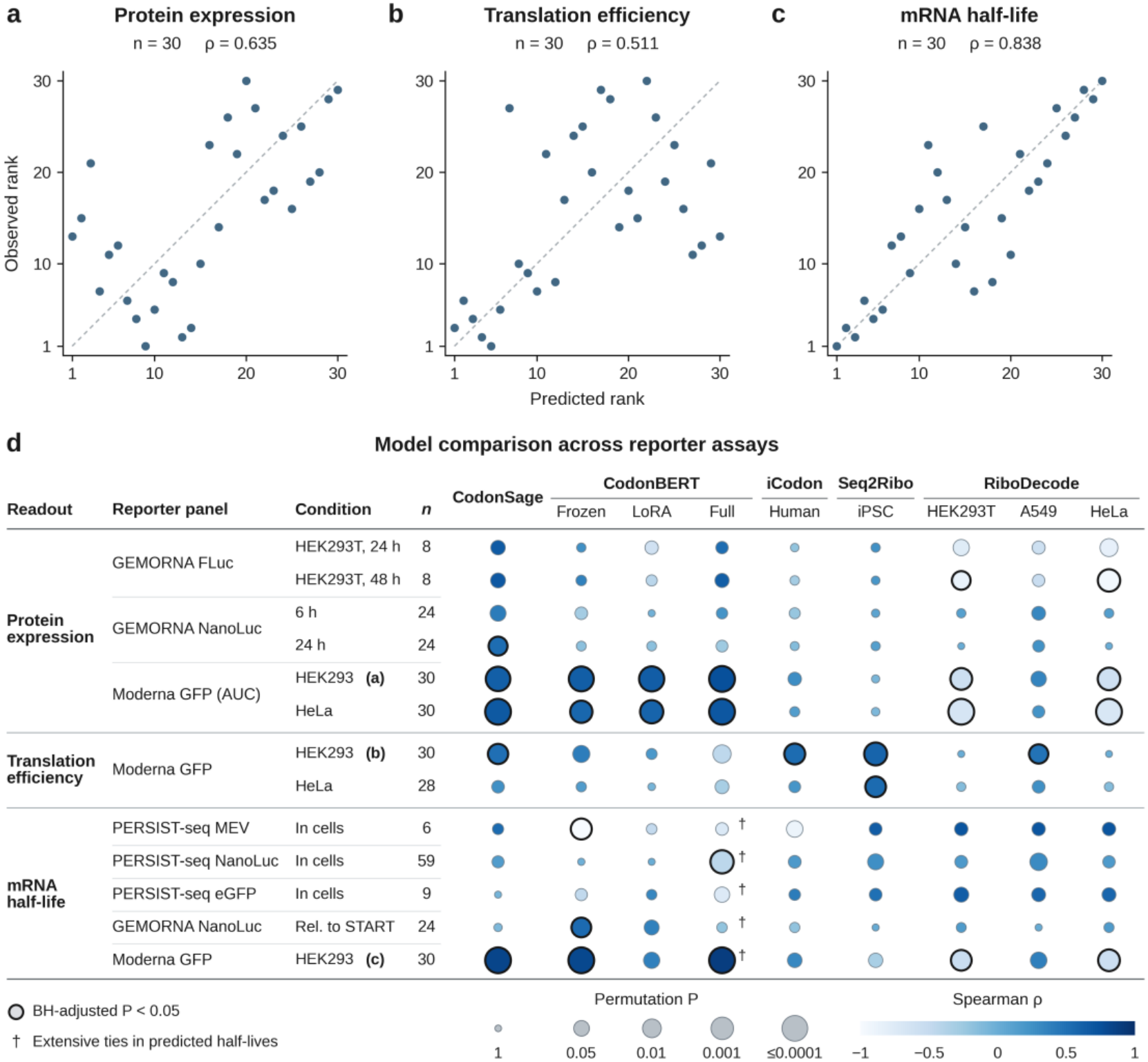
External validation of CodonSage on independent synonymous CDS datasets. **(a-c)** Predicted and observed ranks of 30 synonymous green fluorescent protein (GFP) coding sequences experimentally characterized in HEK293 cells. **(d)** Comparison of within-protein ranking performance across 13 experimental readouts from six reporter panels. Bubble color indicates Spearman’s ρ, and bubble size reflects statistical significance based on two-sided permutation tests. Black outlines indicate Benjamini-Hochberg-adjusted *P* < 0.05.

We first examined the 30 synonymous CDSs encoding GFP from Bicknell et al. measuring protein expression, TE, and mRNA half-life in HEK293 cells. The CodonSage PTR prediction correlated with the area under the GFP expression curve with a Spearman’s ρ = 0.635 (**Fig. 3a**), and 0.511 for TE (**Fig. 3b**) and 0.838 for mRNA half-life (**Fig. 3c**).

Across the six panels, we compared nine model scores with 13 experimental readouts. Several readouts came from the same variants assayed at different time points or in different cell lines (**Fig. 3d**). The CodonSage PTR score correlated positively with all six protein expression readouts (ρ = 0.417-0.690, mean 0.604). CodonSage yielded the highest observed correlation at both time points for each luciferase reporter in GEMORNA. For firefly luciferase (*n* = 8), ρ was 0.667 at 24 h and 0.690 at 48 h. For NanoLuc (*n* = 24), ρ was 0.417 at 6 h and 0.528 at 24 h. For GFP expression, fully fine-tuned CodonBERT yielded the highest correlations in both HEK293 cells (ρ = 0.753 vs. 0.635 for CodonSage) and HeLa cells (ρ = 0.703 vs. 0.686).

TE measurements were available only for the GFP panel. Seq2Ribo showed higher correlations with measured TE than CodonSage in both HEK293 cells (ρ = 0.597 vs. 0.511, *P* = 0.743, *n* = 30) and HeLa cells (ρ = 0.544 vs. 0.260, *P* = 0.282, *n* = 28) while neither difference was statistically significant.

Although correlations between predicted and measured mRNA half-life varied widely across panels, CodonSage had a higher mean Spearman correlation (0.281) than all three CodonBERT variants (−0.235 to 0.126) and iCodon (−0.029). Outside the GFP panel in **Fig. 3c**, CodonSage correlations ranged from −0.088 for the normalized NanoLuc half-life in GEMORNA (*n* = 24) to 0.543 for PERSIST-seq MEV (*n* = 6). In the largest panel, PERSIST-seq NanoLuc (*n* = 59), the correlation was 0.164.

After Benjamini-Hochberg correction across all 117 tests in **Fig. 3d**, five of the 13 CodonSage associations remained significant (adjusted *P* < 0.05), more than any other methods. Notably, CodonSage was the only model with at least one significant positive correlation for each of the three outcomes. Across all 13 readouts, CodonSage achieved the highest mean Spearman correlation (ρ = 0.446), followed by RiboDecode-A549 (ρ = 0.219) and Seq2Ribo (ρ = 0.216). Because four of the five significant CodonSage associations came from the same GFP panel, we further assessed performance by assigning equal weights to the six reporter panels. CodonSage retained the highest mean correlation (ρ = 0.368), followed by Seq2Ribo (ρ = 0.313). Overall, these results support the ability of CodonSage to capture variation among synonymous coding sequences, with the most consistent performance observed for protein expression.

### Ablation study

To investigate the contributions of individual components of CodonSage, we further trained four variants of the model and evaluated their performance on the held-out test set for cross-gene predictions and the six external reporter panels for synonymous CDS ranking (**Table 1**).

We first examined the contribution of shared-private disentanglement by removing the disentanglement module and auxiliary losses. This variant achieved a slightly higher mean Spearman correlation than full model on held-out test set (ρ = 0.549 vs. 0.541, *P* = 0.080) while not stastically significant. For synonymous CDS predictions, removing shared-private disentanglement module reduced the mean Spearman correlation across 13 external panel from 0.446 to 0.311. We next assessed the contribution of task-specific cross-attention. Replacing task-query cross-attention with another layer of self-attention and mean pooling reduced the mean Spearman correlation from 0.541 to 0.527 for cross-gene ranking and from 0.446 to 0.320 for synonymous variant ranking. Restricting prediction to either the codon-private or protein-shared branch reduced the mean Spearman correlation to 0.525 and 0.507, respectively. Note that the protein -shared branch assigns identical scores for CDSs encoding the same protein, which was excluded from the synonymous CDS ranking. The private-only variant also achieved a lower mean Spearman correlation on both cross-gene and synonymous CDS prediction (ρ = 0.525 vs. 0.541, 0.373 vs. 0.446). Collectively, these results suggest that shared-private disentanglement module as well as the joint learning of two branches contribute to the learning of codon-specific representations and facilitate the transfer of predictive information from cross-gene human CDSs to synonymous variants.

**Table 1.** Ablation analysis of CodonSage for cross-gene prediction and synonymous sequence ranking.

| **Model variant** | **Cross-gene prediction (mean ρ)** | **Synonymous CDS ranking (mean ρ)** |
|---|---|---|
| CodonSage (full) | 0.541 | **0.446** |
| without shared-private decomposition | **0.549** | 0.311 |
| Self-attention + mean pooling | 0.527 | 0.320 |
| Private branch only | 0.525 | 0.373 |
| Shared branch only | 0.507 | — |

### Characterization of codon representations

We further examined the representations of protein identity and synonymous CDS variation by randomly selected ten proteins from distinct homology groups in the held-out test set and generated 100 synonymous CDS variants for each protein by replacing 10%, 30%, and 100% of codons with synonymous alternatives. Principal component analysis (PCA) showed that the original CodonFM embeddings and the codon-shared and codon-private representations learned in CodonSage exhibited in distinct distributions (**Fig. 4**). The codon-shared representations revealed more cohesive protein-resolved clusters, while the codon-private representations revealed a wider spread.

**Fig. 4.**
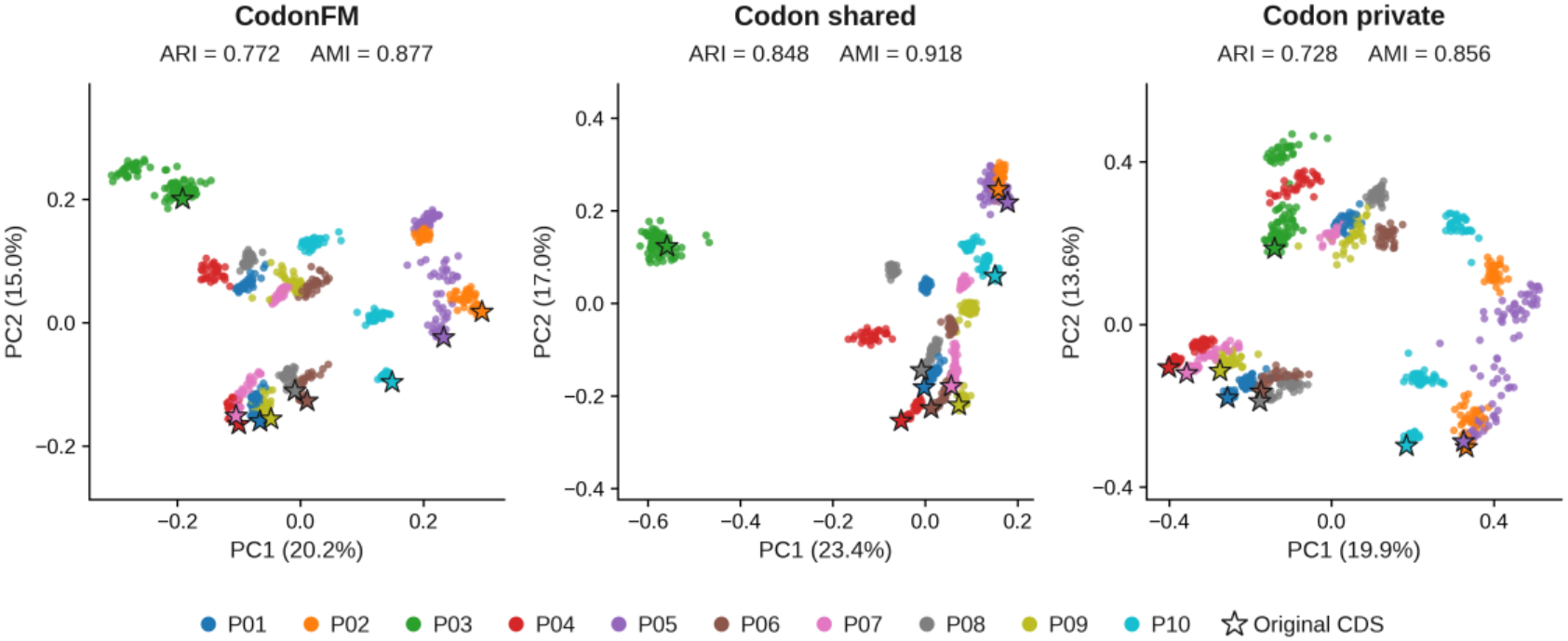
Principal component analysis (PCA) of codon-shared and private representation learned by CodonSage. PCA projections of the original CodonFM embeddings (left), codon-shared representations (middle) and codon-private representations (right). Each color represents one of ten proteins, with dots indicating 100 synonymous variants per protein and stars denoting the original CDSs. Axis percentages indicate explained variance. The adjusted Rand index (ARI) and adjusted mutual information (AMI) quantify agreement between k-means clustering in the original embedding spaces and protein identities.

Principal component analysis (PCA) revealed distinct distributions of the original CodonFM embeddings and the shared and private codon representations learned by CodonSage (Fig. 4). The shared codon representations exhibited more compact protein-specific clusters, whereas the private codon representations showed greater dispersion among synonymous variants. We also performed *k*-means clustering (*k* = 10) on the sequence-level embeddings of the 1,000 synonymous CDSs and assessed the agreement between cluster assignments and protein identities using adjusted Rand index (ARI) and adjusted mutual information (AMI). Among the three representations, the codon-shared representations showed higher concordance with protein identity (ARI = 0.848, AMI = 0.918) than the original CodonFM embeddings (ARI = 0.772, AMI = 0.877), while the codon-private representation revealed the lowest agreement (ARI = 0.728, AMI = 0.856). These results suggested that the codon-shared representation primarily captures differences between proteins, while codon-private representation retains greater relative variation among synonymous CDSs.

### Gradient-guided codon optimization of H7N9 hemagglutinin mRNA

Given the ability of CodonSage to recognize variation in mRNA translational and stability properties among synonymous CDSs, we next explored its application to gradient-guided codon optimization, using H7N9 hemagglutinin mRNA as a study case. We developed a differentiable codon optimization framework based on Gumbel-Softmax relaxation with a straight-through estimator, using CodonSage as the scoring model. At each codon position, candidate codons were restricted to those encoding the correct amino acid. The estimator enabled discrete codon selection during the forward pass while approximating gradients through a continuous relaxation during backpropagation. We froze the model parameters throughout optimization and evaluated CDSs with a weighted combination score based on normalized predictions of PTR, TE, and mRNA half-life.

We took the complete CDS of Influenza A virus (A/Shanghai/02/2013(H7N9)) segment 4 hemagglutinin (HA) gene (NC_026425.1) as the case study and conducted a series of *in silico* optimization experiments under different hyperparameter configurations and numbers of optimization steps. We examined the landscape throughout the optimization and assessed with traditional codon indices and calculated MFE. One candidate sequence from the optimized designs was selected for experimental comparison with the original CDS. The computational and experimental results will be released in future updates.

## Discussion

A major challenge in data-driven codon optimization is the scarcity of experimental data characterizing the effects of synonymous CDSs on translational-related properties. In this study, we developed CodonSage, a multi-task deep learning framework for jointly predicting PTR, TE, and mRNA stability directly from CDSs. By introducing the shared-private representation learning strategy, CodonSage was designed to distinguish protein-associated information from variation related to synonymous codon usage. CodonSage showed consistently competitive performance on held-out cross-gene benchmarks across all three tasks. Furthermore, despite being trained on cross-gene CDSs with hardly any synonymous supervison. Of the 19,100 distinct proteins represented in our training dataset, only 33 (0.17%) were encoded by multiple CDSs. Notably, all 8,947 CDSs with PTR measurements encoded distinct proteins, indicating that the model received no direct supervision for distinguishing synonymous variants in this task. Nevertheless, CodonSage demonstrated the ability to rank synonymous CDSs across external experimental datasets without additional training, with the most consistent performance for protein expression. Together, these results indicate that information learned from natural CDSs can be transferred to the functional prediction of differences among synonymous variants, providing a foundation for data-driven codon optimization.

Although the protein-shared branch does not directly contribute to the ranking of synonymous variants during inference, its inclusion during training stage could facilitate the learning of codon-level representations, which is supported by the ablation study, where the full model achieved a higher mean Spearman correlation for synonymous ranking than the privte-only model (0.446 vs. 0.373, **Table 1**). A possible explanation is that the protein-shared branch provides the alignment for deducting protein-level information, allowing the codon-private branch to focus on synonymous codon usage, and also providing a protein background in the final additive prediction score. Interestingly, removing the shared-private decomposition and its associated auxiliary losses resulted a slightly higher, though not statistically significant, cross-gene correlation, but a lower correlation for synonymous CDSs ranking. This discrepancy suggests that improved performance on cross-gene predictions not necessarily transfer to a better performance to discriminate among synonymous variants, emphasizing the importance of effective disentanglement framework.

Our PCA and clustering analysis (**Fig. 4**) provides further insights on learned representations. Compared with the original CodonFM embeddings, the codon-shared representation exhibited greater clustering agreement with protein identities and lower proportion of synonymous variation, while codon-private representation retained greater proportion of within-protein variation. These observations were consistent with the intended role of the shared representation in capturing common information among CDSs and private representation for synonymous codon usage. However, clustering by protein identity remained notable in the codon-private representation space, suggesting that protein- and codon-level information was still partially intertwined. We speculate that, on the one hand, the ability to rank synonymous variants may be achievable even in absence of a complete disentanglement, and a larger degree of disentanglement may further improve synonymous ranking; while on the other hand, such residue association may partly arise from the constraints imposed by amino acid composition on synonymous codon usage that could hardly fully disentangled.

The predictive performance of CodonSage varied across external experimental datasets, with PTR scores positively correlated with all six protein expression readouts, the mRNA half-lives exhibited a variety across panels. Such discrepancy may be attributed to the following aspects. First a large amount of cut-off values in half-life training sets might interfere learning the ranking ability during training stage. Second, CodonSage was trained on measurements aggregated across tissues, cell types and conditions, without explicitly including cellular context. Furthermore, CodonSage learned from endogenous human CDSs whereas the external panels consist of CDSs predominantly GFP and luciferases, which are heterologous, thus restricting the breadth of the external validation. Larger and more diverse experimental datasets with broader range of proteins and synonymous CDSs would be helpful in evaluation of generalizability.

Beyond the ability of prediction of translation- and stability-related properties, CodonSage provides a potential framework for data-driven codon optimization. As a feature of a simultaneous prediction for PTR, TE and mRNA half-life, CodonSage provides new means to explore the vase synonymous CDS space and assess the potential trade-offs among these properties during codon optimization. It offers an opportunity to modulate mRNA expression and stability during the development of mRNA therapeutics with high efficiency.

Several limitations of the present study remain. First, CodonSage uses CDSs only and therefore does not capture effects from the 5′ and 3′ untranslated regions UTRs, RNA modifications, cellular state, or other experimental contexts. Incorporating these additional features may improve the prediction in a variety of biological contexts. Second, although the ablation study supports the contribution of shared-private representation learning for synonymous ranking, a more effective disentanglement may be demanded for improved performance. Further studies with larger experimental datasets of synonymous CDSs may provide more insights into codon-related regulation of mRNA expression. Ultimately, CodonSage provides a phenotype-oriented complement to conventional codon optimization objectives and could be combined with sequence search or generative design methods to prioritize synonymous CDSs for improved expression and stability.

In conclusion, our study demonstrates that learning from cross-gene human CDSs can be transferred to the ranking ability of synonymous variants without additional supervision. By integrating protein- and codon-level representations within the multi-task learning framework, CodonSage provides a computational approach for investigating the relationship between synonymous codon usage and translational properties, with potential applications in data-driven codon optimization and mRNA therapeutics.

## Methods

### Dataset collection

We assembled the datasets for the three tasks of PTR, TE and stability prediction from publicly available experimental resources. For the PTR prediction task, we obtained the PTR dataset across 29 human tissues (https://doi.org/10.6084/m9.figshare.21379197, last access on September 30, 2026)^24^, which includes 232,688measurements of 11,575 proteins^31^. For the TE prediction task, we constructed the TE dataset with 320 Ribo-seq and RNA-seq sample pairs across 24 human tissues and cell lines generated by the RiboDecode research^10^. For the stability prediction task, we retrieved the thresholded experimental stability data from the TTDB^25^, which contained 2,172,566 records for 89,938 genes in 5 species. Half-lives were capped at the 75^th^ percentile to limit extreme values, and we retained only human entries with positive half-life and decay-rate values, yielding 1,343,346 records across 29,449 genes.

### Data preprocessing

We preprocessed the measurements in each dataset to construct the prediction targets for the three tasks. Because CodonSage uses CDS sequence as the sole input, measurements across tissues or experimental contexts were aggregated to yield a single gene-level target for each task. The PTR data were provided as log10-transformed PTRs. The median across all tissues with an available PTR measurement was used as the prediction target for each gene.

For the TE task, we used the aligned gene-by-sample RNA and RPF RPKM matrices provided by RiboDecode^10^ and calculated TE for each gene-sample pair as TE = log_2_[(RPF + 10^−3^)/(RNA + 10^−3^)]. The 320 samples were then grouped by unique combinations of study, cell type, and condition, resulting in 74 experimental contexts. For each gene, TE values were averaged across samples within each context and the median across all available contexts was used as the prediction target.

For the stability task, median across all available half-life measurements was used as the prediction target for each gene. Gene identifiers for all three tasks were matched to their corresponding CDSs using the reference file provided by RiboDecode^10^, whose processing pipeline used the GRCh38 reference genome and GENCODE v28 annotation. Quality control was then applied to all matched CDSs. Entries were removed if CDS length was not divisible by 3, the encoded protein exceeded 2,046 amino acids, or the sequence contained an internal stop codon. For all retained CDSs, the terminal stop codon was removed before model input.

To reduce sequence-similarity leakage across data splits, we first pooled the unique CDSs from all three tasks, translated them into protein sequences, and removed duplicates. We then performed an all-vs-all protein alignment using MMseqs2^32^, retaining matches with amino acid identity ≥ 30% and both query and target coverage ≥80%. Each retained match was represented as an undirected homology edge, and additional edges were added to connect protein isoforms sharing the same Ensembl gene ID^33^. Connected components of the resulting graph were identified using a union-find algorithm and treated as indivisible units. Large components containing more than 1% of all CDSs in the pooled dataset, or more than 1% of the CDSs in any individual prediction task, were excluded before partitioning. The remaining components were split into training, validation, and test sets using a multi-objective optimization procedure targeting an 80:10:10 ratio. The optimization balanced the total number of CDSs, representation of the three prediction tasks and their label combinations, target-value distributions, and protein-length distributions across the three partitions. Components were assigned using a greedy search and further refined by component moves and swaps to reduce imbalance. This resulted in 19,158 CDSs in the training set, 2,402 in the validation set, and 2,400 in the test set.

### CodenSage model design

#### Model architecture

We developed a sequence-based multi-task model to jointly predict PTR, TE and mRNA stability from CDSs. For a CDS with *L* ≤ 2046 codons, the frozen CodonFM-1B^22^ encoder produced the representation *C_raw_* ∈ ℝ*^L^*^×2048^. The CDS was translated to the amino acid sequence and processed by the frozen ESMC-600M^23^, to obtain a protein representation *E_raw_* ∈ ℝ*^L^*^×1152^. Special tokens including <CLS>, <SEP> and <EOS> were then removed from both embeddings, and the two representations were aligned using one-to-one correspondence between codons and amino acids. Separate projection modules each applying layer normalization, linear transformation, activation and layer normalization, mapped both representations to a common dimension of *d* = 512, yielding a CodonFM representation *C* and an ESMC representation *E* with *C*, *E* ∈ ℝ*^L^*^×512^, and layer normalization (LayerNorm) and Gaussian Error Linear Unit (GELU) activation were used throughout the model. The parameters of both pretrained language model were kept frozen.

Since the CodonFM representation captures both protein- and codon-level contributions, we disentangled the CodonFM representation into protein-shared component and the codon-private component, using the protein representation to constrain the shared representation. Separate position-wise encoders produced *C*_shared_ = *f_c_* (*C*) and *E*_shared_ = *f_e_*(*E*) . Auxiliary objectives encouraged these representations to agree at both the position and sequence levels (**Fig. 1b**). The protein-shared branch took *E*_shared_ as input, while for the codon-private branch, a decoder *g_c_* mapped *C*_shared_ back into the feature space of *C*. We then subtracted the decoded component at each position and applied an encoder *f_p_* to the residual to obtain

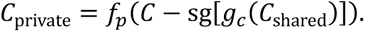

The three encoders and the decoder were all position-wise multilayer perceptrons (MLPs), each with a single 512-unit hidden layer and GELU activation. We applied the stop-gradient operator sg only to the decoded component in the subtraction. The auxiliary reconstruction losses could still update *g_c_*.

Each branch contextualized its input with one Transformer encoder layer with 8 self-attention heads. We learned one query per task and used the query matrix *Q* ∈ ℝ^3×512^ for both branches. Each branch updated these queries through its own eight-head cross-attention block, using the contextualized embeddings at all valid positions as keys and values. Both attention layers masked padding positions.

Each branch had three independent SwiGLU regression heads, each mapping one updated query to a scalar. For task *t*, the prediction on the standardized target scale was

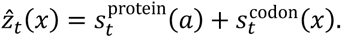

At inference, synonymous CDSs with identical translated inputs and position masks receive the same protein-shared score. Their ranking for each task therefore depends entirely on the codon-private score.

#### Training objective

We trained CodonSage to predict both the measured values and the relative ordering of CDSs for each task. We applied both supervised losses to the sum of the two branch scores. Seven auxiliary terms constrained the shared and private representations before self-attention (**Fig. 1b**). At each epoch, we shuffled the training CDSs and evaluated the objective in consecutive windows of up to 64 sequences, where each window constituted an effective batch, with individual samples processed using a micro batch size of 1. We adopted this strategy for reduce activation memory requirements. The number of sequences in a window was denoted by *B*.

The targets were log_10_PTR, log_2_TE and ln(1 + ℎ), where ℎ denotes mRNA half-life in hours. We standardized each target using the mean and standard deviation of its observed training labels. Let *z_it_* and *ẑ_it_* denote the standardized target and prediction for CDS *i* and task *t*, and let *I_t_* index the CDSs with an observed label for *t* in the window. We minimized the task-averaged mean squared error

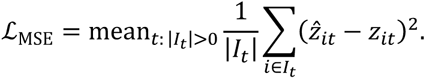

For training the ranking ability, we compared all pairs of labeled CDSs in the window, regardless of protein identity. We excluded near ties and listed the higher target first, giving 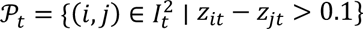. We used a pairwise logistic loss based on RankNet^34^ with temperature *τ_r_* = 0.2,

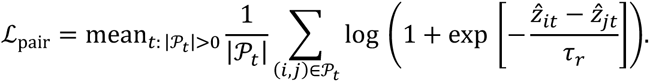

Each loss gave equal weight to tasks with eligible observations or pairs. A loss contributed zero if no task qualified.

For CDS *i*, let 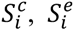 and *P_i_* denote *C*_shared_, *E*_shared_ and *C*_private_, respectively. At each aligned position ℓ, we encouraged agreement between the two shared representations and penalized overlap between the shared and private codon representations. We first averaged over the *L_i_* valid positions of each CDS and then over CDSs, denoting this average by ⟨⋅⟩.

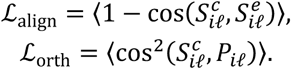

At the sequence level, we used a symmetric, multi-positive variant of InfoNCE. For each branch *b* ∈ {*c*, *e*}, we averaged 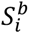 over valid positions to obtain 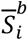 . Separate MLPs with 256 hidden units projected these vectors to 128 dimensions, followed by l_2_ normalization to give 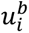. The two branch of the same CDS always formed a positive pair. The positive set A*_i_* also included any other CDS in the window with an identical amino acid sequence after removing terminal stop symbols. With 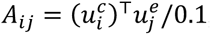, we computed as:

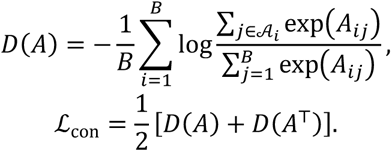

To encourage the shared representations to be interchangeable, we reconstructed each projected input from its own shared representation and from that of the other branch. Both codon reconstructions used the same decoded private component. With *g_c_*, *g_e_* and *g_p_* denoting the codon, protein and private decoders, the four reconstructions were:

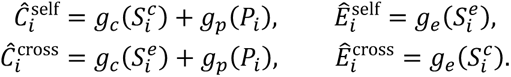

We stopped gradients through the reconstruction targets. For *d* = 512, let 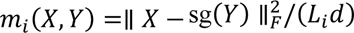 over valid positions. We weighted self- and cross-reconstruction equally and assigned half as much weight to protein reconstruction as to codon reconstruction,

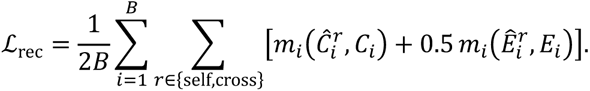

To discourage collapse of the shared representations, we penalized low variation both across positions within a CDS and across CDSs within a window. For a matrix *X* with *d* columns, we defined 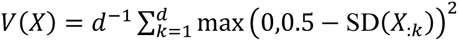, where SD is the population standard deviation across rows. Let *F^b^* be the *B* × *d* matrix with rows 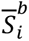 before contrastive projection.

The two penalties were:

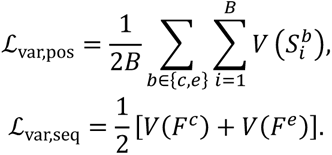

As individual features can vary even when most of the variation lies along a few directions. We therefore also penalized low effective rank. We centered each column of *F^b^* to obtain *H^b^* and formed the Gram matrix *G^b^* = *H^b^*(*H^b^*)^T^. We measured effective rank by the participation ratio and set its target to half the maximum possible rank after centering, *r*_0_ = 0.5min(*B* − 1, *d*).

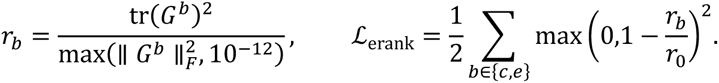

We set each variance or rank penalty to zero when its input had fewer than two rows.

We combined the two supervised losses and seven auxiliary terms with fixed weights,

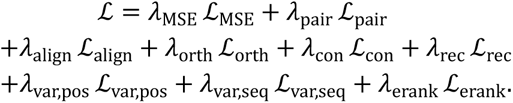

Where the hyperparameters are listed as **Supplementary Table 1**.

#### Implementation details

CodonSage was trained using AdamW with a learning rate of 10^−5^, weight decay of 10^−4^, dropout of 0.1, and gradient-norm clipping at 1.0. As individual sequences were long, training used micro-batches of one sequence. Consecutive micro-batches were grouped into virtual windows of 64 samples, within which the ranking, contrastive, pooled-variance, and effective-rank objectives were computed. Training was run for up to 20 epochs, and the final checkpoint was selected according to validation macro-averaged Spearman correlation across the three tasks.

We trained for 20 epochs (300 updates per epoch) using AdamW with a constant learning rate of 10^−5^ and weight decay of 10^−4^. We excluded biases, task queries, output scales and attention-block layer normalization parameters from weight decay. We set the dropout probability to 0.1. Before each update, we clipped the global gradient l_2_ norm to 1.0.

To compute losses across up to 64 CDSs while processing one sequence at a time, we used two-pass gradient caching^35^. The first pass recorded predictions, pooled shared representations and contrastive embeddings without retaining computation graphs. We cached the gradients of the window-level losses with respect to these outputs. The second pass recomputed each sequence’s outputs with the same dropout masks and backpropagated the cached gradients alongside those of the per-sequence losses. We performed one update per window.

After each epoch, we computed Spearman’s ρ for each task over validation CDSs with an observed label for that task. We used the checkpoint with the highest unweighted mean of the three correlations for both internal testing and external evaluation (**Supplementary Fig. S3.**).

### Model Evaluation

#### Evaluation metrics

Predictive performance was primarily assessed using Pearson correlation coefficient (Pearson’s *r*) and Spearman rank correlation coefficient (Spearman’s *ρ*) and Spearman rank correlation coefficient (Spearman’s ρ) between predicted and ground truth labels. The latter is particularly relevant to the codon optimization, where candidate synonymous sequences are often prioritized based on the predicted results. To quantify uncertainty in model performance, we calculated 95% confidence intervals (CI) for both correlation metrics using 10,000 paired bootstrap resamples of the predicted and ground truth values.

#### Ablation study

We trained each of four variants using the same data split, frozen pretrained models, training schedule and random seed 1 as the full model. For each variant, we selected the checkpoint with the highest mean validation Spearman correlation across the three tasks and used it for both evaluations (**Supplementary Fig. S4.**).

The variant without decomposition applied separate position-wise MLPs to the projected codon and protein embeddings. It retained both task-query readouts and summed predictions. We trained it with the MSE and ranking losses alone, so this comparison assessed the joint contribution of the decomposition and all seven auxiliary losses. In the second variant, we replaced task-query cross-attention in each branch with a second self-attention layer and averaged its outputs over valid positions. The three task heads in each branch received the same pooled representation. The two remaining variants used either the codon-private or the protein-shared branch alone for prediction. Both single-readout variants and the mean-pooling variant retained the shared-private decomposition and all auxiliary losses.

#### Benchmarking and comparative methods

We benchmarked CodonSage against three configurations of CodonBERT (frozen encoder, low-rank adaptation and full fine-tuning), iCodon, Seq2Ribo and the translation predictor provided with RiboDecode. The main comparison used identical held-out test set with sequences restricted to CDSs of at most 1,022 codons, yielding 994, 945 and 1,593 sequences for PTR, translation efficiency and mRNA half-life, respectively.

CodonBERT was initialized from the publicly released pretrained checkpoint. Sequences exceeding 1,022 codons were excluded rather than truncated to fit the 1,024-token context window. All three configurations used the same training, validation and test partitions. For CodonBERT-Frozen, the encoder was fixed, and final-layer codon embeddings were averaged after masking padding and special tokens. Three task-specific regression heads comprised a 768-to-256 linear layer, GELU activation, dropout of 0.2 and a 256-to-1 output layer. The heads were trained with masked MSE and AdamW using a learning rate of 10⁻³, weight decay of 10⁻⁴ and batch size of 256. We selected the checkpoint with the highest mean validation Spearman correlation across tasks.

CodonBERT-LoRA and CodonBERT-Full were trained separately for PTR, log₂ TE and mRNA half-life. LoRA used rank-stabilized adapters on the attention query and value projections (rank 32, scaling parameter 32 and dropout 0.1), while full fine-tuning updated all model parameters. Both configurations minimized mean squared error using AdamW with an initial learning rate of 5 × 10⁻⁵, and an effective batch size of 128. We minimized MSE on the original label scales and selected the checkpoint with the lowest validation loss for each task.

We used the human mRNA stability score from iCodon R package (version 0.0.0.9000) in its original direction, the induced pluripotent stem cell (iPSC) TE score from Seq2Ribo and the HEK293T, A549 and HeLa translation scores from RiboDecode (version 1.1.0). For the reporter panels, Seq2Ribo used CDS-only inputs and 100 simulation runs per sequence. We evaluated each score against all three outcomes without recalibration.

### Statistical Analysis

Statistical analyses were performed in Python 3.12.13 using NumPy 2.4.6, pandas 2.3.3 and SciPy 1.15.3, and figures were generated using Matplotlib 3.10.9. Predictive performance was assessed using Pearson’s correlation coefficient (*r*) and Spearman’s rank correlation coefficient (ρ), with average ranks assigned to ties in all rank analyses. For **Fig. 2d**, we ranked predictions and observations separately within each task, with rank 1 assigned to the lowest value. We converted rank *R* among *n* observations to the percentile 100(*R* − 0.5)/*n* and calculated the median observed percentile within each decile of predicted scores.

For differences in Spearman’s ρ, we used a Wald test with a standard normal reference distribution. We estimated the standard error as the standard deviation of the correlation differences across 10,000 paired bootstrap resamples of CDSs. We applied the same test to GFP TE predictions from Seq2Ribo and CodonSage separately in HEK293 and HeLa cells. All tests were two-sided. The internal tests and the two GFP TE comparisons used unadjusted *P* values.

For each of the 13 readouts in **Fig. 3d**, we computed Spearman’s ρ on the same variants for all nine scores. We retained tied predictions, including those from fully fine-tuned CodonBERT, which produced only two to five distinct half-life predictions per panel. We summarized each outcome and overall performance by averaging correlations with equal weight per readout. To give each panel equal weight, we also averaged correlations within each panel and then averaged the six panel means. We tested all nine scores for association using the same permutations of the observed ranks. Let *k* count permutations with 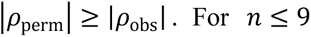, we enumerated all permutations and calculated *P* = *k*/*n*!. For larger panels, we drew 99,999 random permutations and calculated *P* = (*k* + 1)/100,000. We applied the Benjamini-Hochberg procedure across the 117 association tests. For each score, we counted positive correlations with adjusted *P* < 0.05.

### Gradient-guided sequence optimization

We used the straight-through Gumbel-Softmax estimator^36^ to estimate gradients through discrete codon choices. At a position with *K* synonymous codons and logits *θ*_1_, …, *θ_K_*, we drew independent Gumbel variables

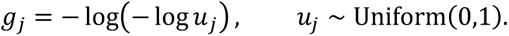

At temperature *τ* > 0, the relaxed weight for codon *j* was

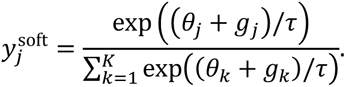

Using the same Gumbel samples, we selected a single codon for the forward pass and represented it by a one-hot vector,

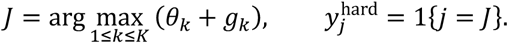

We combined the discrete and relaxed representations using the stop-gradient operator sg,

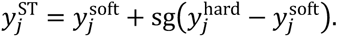

The predictor therefore received a discrete input, while backpropagation used the derivatives of the continuous relaxation,

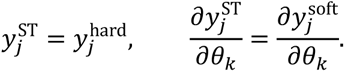

The straight-through gradient estimate is biased. For fixed logits, the temperature controls the smoothness of the relaxation and leaves the distribution of the discrete sample unchanged.

## Data and code availability

The raw RNA-seq and Ribo-seq data analyzed in this study were sourced from the RPFdb database (https://sysbio.gzzoc.com/rpfdb/). The mRNA half-life data are from TTDB (https://sysbio.gzzoc.com/ttdb/index.html). The protein to RNA ratio data is Additional File 2 from (https://doi.org/10.6084/m9.figshare.c.6260508). The external validation datasets were obtained from the supplementary materials of Bicknell et al. (https://doi.org/10.1016/j.celrep.2024.114098), Zhang et al. (https://doi.org/10.1126/science.adr8470), and Supplementary Data 1 and 6 of Leppek et al. (https://doi.org/10.1038/s41467-022-28776-w). Code will be released soon.

## Funding

This work was supported by The Jiangsu Provincial Health Commission Key Scientific Research Project (Grant No. K2023001), the Natural Science Foundation of Jiangsu Province General Program (Grant No. BK20251959), the Key Project of Science and Technology Plan of Jiangsu Provincial Bureau of Disease Control and Prevention, and the National Natural Science Foundation of China (Grant No. 82600310).

## Notes

### Competing Interest Statement

The authors have declared no competing interest.

## References

1. Qin, S.; Tang, X.; Chen, Y.; Chen, K.; Fan, N.; Xiao, W.; Zheng, Q.; Li, G.; Teng, Y.; Wu, M.; Song, X., mRNA-based therapeutics: powerful and versatile tools to combat diseases. Signal Transduction and Targeted Therapy 2022, 7 (1), 166.

2. Chien, K. R.; Foo, K. S.; Witman, N., Towards mRNA therapeutics 2.0. Nature Reviews Drug Discovery 2026.

3. Żak, M. M.; Zangi, L., Clinical development of therapeutic mRNA applications. Molecular Therapy 2025, 33 (6), 2583–2609.

4. Gao, B.; He, S.; Sun, Q., Strategies to Improve the Stability and Translation of Therapeutic mRNAs. Annual Review of Chemical and Biomolecular Engineering 2026, 17 (Volume 17, 2026), 309-324.

5. Metkar, M.; Pepin, C. S.; Moore, M. J., Tailor made: the art of therapeutic mRNA design. Nature Reviews Drug Discovery 2024, 23 (1), 67–83.

6. Leppek, K.; Byeon, G. W.; Kladwang, W.; Wayment-Steele, H. K.; Kerr, C. H.; Xu, A. F.; Kim, D. S.; Topkar, V. V.; Choe, C.; Rothschild, D.; Tiu, G. C.; Wellington-Oguri, R.; Fujii, K.; Sharma, E.; Watkins, A. M.; Nicol, J. J.; Romano, J.; Tunguz, B.; Diaz, F.; Cai, H.; Guo, P.; Wu, J.; Meng, F.; Shi, S.; Participants, E.; Dormitzer, P. R.; Solórzano, A.; Barna, M.; Das, R., Combinatorial optimization of mRNA structure, stability, and translation for RNA-based therapeutics. Nature Communications 2022, 13 (1), 1536.

7. Jung, S.-J.; Seo, J. J.; Lee, S.; Hyun, S.-I.; Lee, J.-e.; Lee, S.; Lee, Y.; Chang, H.; Lee, H.; Kim, J.-H.; Kim, V. N., RNA stability enhancers for durable base-modified mRNA therapeutics. Nature Biotechnology 2025.

8. Zhang, H.; Zhang, L.; Lin, A.; Xu, C.; Li, Z.; Liu, K.; Liu, B.; Ma, X.; Zhao, F.; Jiang, H.; Chen, C.; Shen, H.; Li, H.; Mathews, D. H.; Zhang, Y.; Huang, L., Algorithm for optimized mRNA design improves stability and immunogenicity. Nature 2023, 621 (7978), 396–403.

9. Bicknell, A. A.; Reid, D. W.; Licata, M. C.; Jones, A. K.; Cheng, Y. M.; Li, M.; Hsiao, C. J.; Pepin, C. S.; Metkar, M.; Levdansky, Y.; Fritz, B. R.; Andrianova, E. A.; Jain, R.; Valkov, E.; Köhrer, C.; Moore, M. J., Attenuating ribosome load improves protein output from mRNA by limiting translation-dependent mRNA decay. Cell Reports 2024, 43 (4).

10. Li, Y.; Wang, F.; Yang, J.; Han, Z.; Chen, L.; Jiang, W.; Zhou, H.; Li, T.; Tang, Z.; Deng, J.; He, X.; Zha, G.; Hu, Z.; Hu, Y.; Wu, L.; Zhan, C.; Sun, C.; He, Y.; Xie, Z., Deep generative optimization of mRNA codon sequences for enhanced mRNA translation and therapeutic efficacy. Nature Communications 2025, 16 (1), 9957.

11. Vostrosablin, N.; Lim, S.; Gopal, P.; Brazdilova, K.; Parajuli, S.; Wei, X.; Gromek, A.; Prihoda, D.; Spale, M.; Muzdalo, A.; Greig, J.; Yeo, C.; Wardyn, J.; Mejzlik, P.; Henry, B.; Partridge, Anthony W.; Bitton, Danny A., mRNAid, an open-source platform for therapeutic mRNA design and optimization strategies. NAR Genomics and Bioinformatics 2024, 6 (1).

12. Nieuwkoop, T.; Terlouw, B. R.; Stevens, K. G.; Scheltema, Richard A.; de Ridder, D.; van der Oost, J.; Claassens, Nico J., Revealing determinants of translation efficiency via whole-gene codon randomization and machine learning. Nucleic Acids Research 2023, 51 (5), 2363–2376.

13. Heuschkel, J.; Kingsley, L.; Pefaur, N.; Nixon, A.; Cramer, S., Advancing codon language modeling with synonymous codon constrained masking. Nucleic Acids Research 2026, 54 (5).

14. Lock, E. F.; Hoadley, K. A.; Marron, J. S.; Nobel, A. B., Joint and individual variation explained (JIVE) for integrated analysis of multiple data types. The Annals of Applied Statistics 2013, 7 (1), 523–542, 20.

15. Argelaguet, R.; Velten, B.; Arnol, D.; Dietrich, S.; Zenz, T.; Marioni, J. C.; Buettner, F.; Huber, W.; Stegle, O., Multi-Omics Factor Analysis—a framework for unsupervised integration of multi-omics data sets. Molecular Systems Biology 2018, 14 (6), MSB178124.

16. Argelaguet, R.; Arnol, D.; Bredikhin, D.; Deloro, Y.; Velten, B.; Marioni, J. C.; Stegle, O., MOFA+: a statistical framework for comprehensive integration of multi-modal single-cell data. Genome Biology 2020, 21 (1), 111.

17. Wang, F.-a.; Yi, C.; Chen, J.; He, R.; Liu, J.; Li, Y., scTFBridge: a disentangled deep generative model informed by TF-motif binding for gene regulation inference in single-cell multi-omics. Nature Communications 2025, 16 (1), 9166.

18. Weinberger, E.; Lopez, R.; Huetter, J.-C.; Regev, A., Disentangling shared and group-specific variations in single-cell transcriptomics data with multiGroupVI. In Proceedings of the 17th Machine Learning in Computational Biology meeting, David, A. K.; Sara, M.; Su-In, L., Eds. PMLR: Proceedings of Machine Learning Research, 2022; Vol. 200, pp 16–32.

19. Weinberger, E.; Lin, C.; Lee, S.-I., Isolating salient variations of interest in single-cell data with contrastiveVI. Nature Methods 2023, 20 (9), 1336–1345.

20. Zhang, Z.; Zhao, X.; Bindra, M.; Qiu, P.; Zhang, X., scDisInFact: disentangled learning for integration and prediction of multi-batch multi-condition single-cell RNA-sequencing data. Nature Communications 2024, 15 (1), 912.

21. Novella-Rausell, C.; Peters, D. J. M.; Mahfouz, A., Integrative Learning of Disentangled Representations from Single-Cell RNA-Sequencing Datasets. Computational and Structural Biotechnology Journal 2026, 35 (1), 0015.

22. Darabi, S.; Cao, F.; Naghipourfar, M.; Rabhi, S.; Sethia, A.; Gion, K.; Grewal, J.; Cohen, J.; Greenleaf, W. J.; Sundaram, L., Learning the Language of Codon Translation with CodonFM. 2025.

23. Candido, S.; Hayes, T.; Derry, A.; Rao, R.; Lin, Z.; Verkuil, R.; Wu, B. Z.; Lee, J. S.; Bruguera, E. S.; Keval, J. A.; Kopylov, M.; Pak, J. E.; Wu, W.; Thomas, N.; Mataraso, S.; Hsu, A.; Trotman-Grant, A. C.; Fatras, K.; dos Santos Costa, A.; Badkundri, R.; Akın, H.; Oktay, D.; Deaton, J.; Montabana, E.; Sitwala, H.; Yu, Y.; Wiggert, M.; Carlin, D. A.; Goering, A. W.; Blazejewski, T.; Sandora, M.; Hla, M.; Jia, T. Z.; Kloker, L. H.; Sofroniew, N. J.; Uehara, M.; Pannu, J.; Bachas, S.; Liu, D. S.; Sercu, T.; Rives, A., Language Modeling Materializes a World Model of Protein Biology. bioRxiv 2026, 2026.06.03.729735.

24. Hernandez-Alias, X.; Benisty, H.; Radusky, L. G.; Serrano, L.; Schaefer, M. H., Using protein-per-mRNA differences among human tissues in codon optimization. Genome Biology 2023, 24 (1), 34.

25. Jiang, H.; Xu, Z.; Li, T.; Wang, J.; Xie, Z., TTDB: a comprehensive Transcriptome Turnover Database for exploring mRNA stability. Nucleic Acids Research 2026, 54 (D1), D350–D357.

26. Diez, M.; Medina-Muñoz, S. G.; Castellano, L. A.; da Silva Pescador, G.; Wu, Q.; Bazzini, A. A., iCodon customizes gene expression based on the codon composition. Scientific Reports 2022, 12 (1), 12126.

27. Kaynar, G.; Kingsford, C., seq2ribo: structure-aware integration of machine learning and simulation to predict ribosome location profiles from RNA sequences. Bioinformatics 2026, 42 (Supplement_1).

28. Li, S.; Moayedpour, S.; Li, R.; Bailey, M.; Riahi, S.; Kogler-Anele, L.; Miladi, M.; Miner, J.; Pertuy, F.; Zheng, D.; Wang, J.; Balsubramani, A.; Tran, K.; Zacharia, M.; Wu, M.; Gu, X.; Clinton, R.; Asquith, C.; Skaleski, J.; Boeglin, L.; Chivukula, S.; Dias, A.; Strugnell, T.; Montoya, F. U.; Agarwal, V.; Bar-Joseph, Z.; Jager, S., CodonBERT large language model for mRNA vaccines. Genome Research 2024, 34 (7), 1027–1035.

29. Zhang, H.; Liu, H.; Xu, Y.; Huang, H.; Liu, Y.; Wang, J.; Qin, Y.; Wang, H.; Ma, L.; Xun, Z.; Hou, X.; Lu, T. K.; Cao, J., Deep generative models design mRNA sequences with enhanced translational capacity and stability. Science 2025, 390 (6773), eadr8470.

30. Faizi, M.; Sakharova, H.; Lareau, L. F., A generative language model decodes contextual constraints on codon choice for mRNA design. bioRxiv 2025, 2025.05.13.653614.

31. Eraslan, B.; Wang, D.; Gusic, M.; Prokisch, H.; Hallström, B. M.; Uhlén, M.; Asplund, A.; Pontén, F.; Wieland, T.; Hopf, T.; Hahne, H.; Kuster, B.; Gagneur, J., Quantification and discovery of sequence determinants of protein-per-mRNA amount in 29 human tissues. Molecular Systems Biology 2019, 15 (2), MSB188513.

32. Kallenborn, F.; Chacon, A.; Hundt, C.; Sirelkhatim, H.; Didi, K.; Cha, S.; Dallago, C.; Mirdita, M.; Schmidt, B.; Steinegger, M., GPU-accelerated homology search with MMseqs2. Nature Methods 2025, 22 (10), 2024–2027.

33. Yates, A. D.; Austine-Orimoloye, O.; Azov, A. G.; Barba, M.; Barnes, I.; Barrera-Enriquez, V. P.; Becker, A.; Bennett, R.; Berry, A.; Bhai, J.; Bhurji, S. K.; Branco Lins, P. R.; Brooks, L.; Budhanuru Ramaraju, S.; Campbell, L. I.; Carbajo Martinez, M.; Carpenter, J.; Charkhchi, M.; Cortes, L. A.; Davidson, C.; Dickson, S.; Dodiya, K.; Donaldson, S.; El Houdaigui, B.; El Naboulsi, T.; Fairbrother-Browne, A.; Falola, O.; Fatima, R.; Gonzalez Martinez, J.; Gurbich, T.; Hall, H.; Hardy, M.; Hollis, Z.; Hunt, T.; Kay, M.; Kaikala, V.; Lazar, A.; Lemos, D.; Lodha, D.; Mathlouthi, N.; Merino, G. A.; Merritt, R.; Mirabueno, L. P.; Mushtaq, A.; Nakib Hossain, S.; Pérez-Silva, J. G.; Piližota, I.; Poppleton, D.; Prosovetskaia, I.; Raj, S.; Salam, A. I. A.; Saraf, S.; Sinha, S.; Sipos, B.; Sitnik, V.; Suner, M.-M.; Surapaneni, L.; Tierney, J. A. S.; Urbina-Gómez, D.; Veidenberg, A.; Walsh, T. A.; Allen, J. M.; Alvarez-Jarreta, J.; Cheema, J.; Batista da Rocha, J.; De Silva, N. H.; Tricomi, F. F.; Giorgetti, S.; Ilsley, G. R.; Keatley, J.; Loveland, J. E.; Mudge, J. M.; Naamati, G.; Tate, J.; Willhoft, N. L.; Winterbottom, A.; Flint, B. R.; Frankish, A.; Haggerty, L.; Hunt, S. E.; Clark, E. L.; Dyer, S. C.; Freeberg, M. A.; Martin, F. J.; Finn, R. D., Ensembl 2026. Nucleic Acids Research 2026, 54 (D1), D1053–D1060.

34. Burges, C. J. C.; Shaked, T.; Renshaw, E.; Lazier, A.; Deeds, M.; Hamilton, N.; Hullender, G. Learning to Rank using Gradient Descent; 2005.

35. Gao, L.; Zhang, Y.; Han, J.; Callan, J. In *Scaling Deep Contrastive Learning Batch Size under Memory Limited Setup*, Online, August; Association for Computational Linguistics: Online, 2021; pp 316–321.

36. Jang, E.; Gu, S. S.; Poole, B., Categorical Reparameterization with Gumbel-Softmax. ArXiv 2016, abs/1611.01144.

