## Supporting Information for "CodonSage: Translation- and stability-aware modeling of coding sequences via codon-protein representation disentanglement"

### for

### Supplementary Fig. S1. Spearman correlations across all 48 external reporter readouts

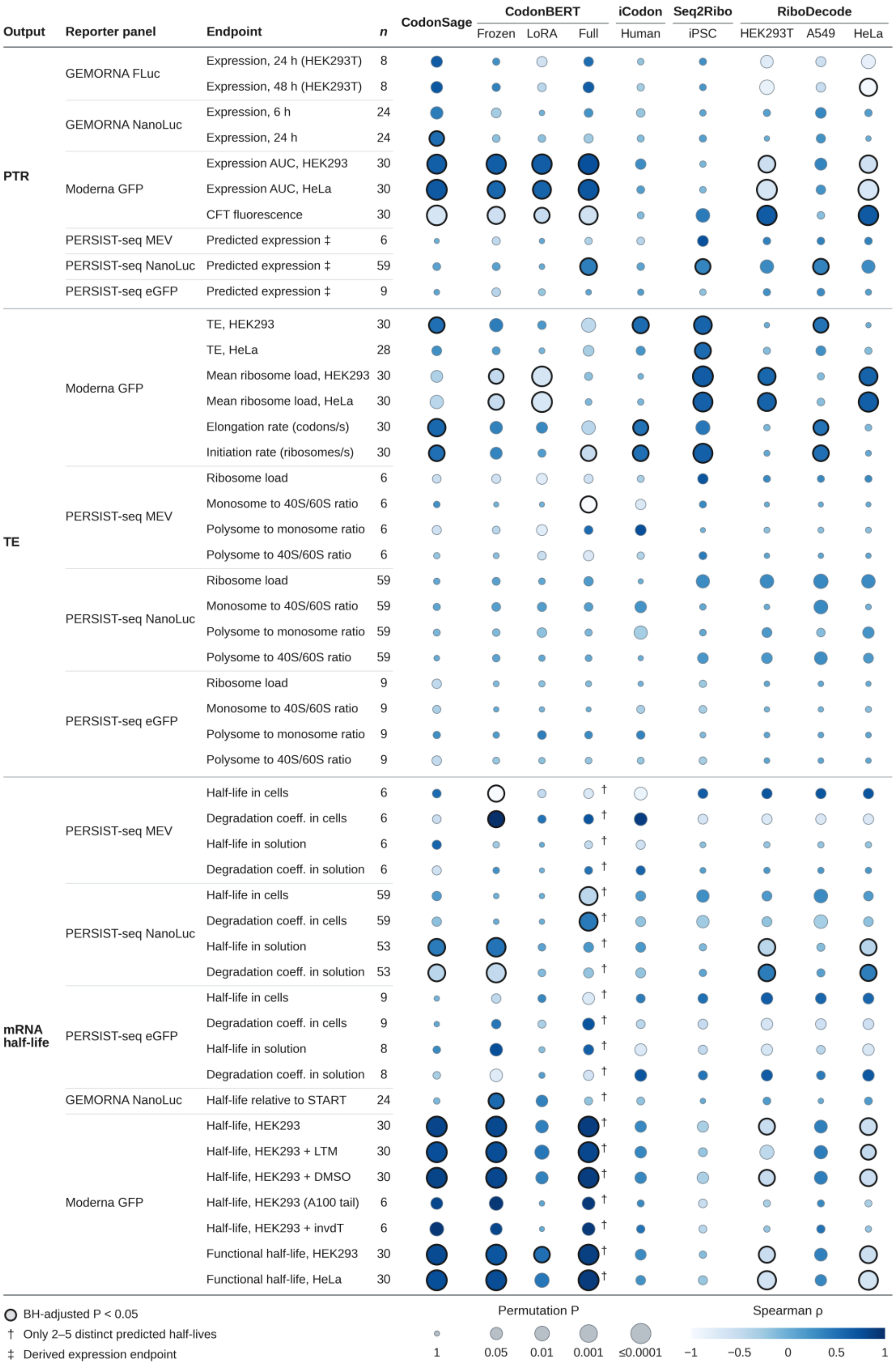

**Supplementary Fig. S2. Pearson correlations across all 48 external reporter readouts**

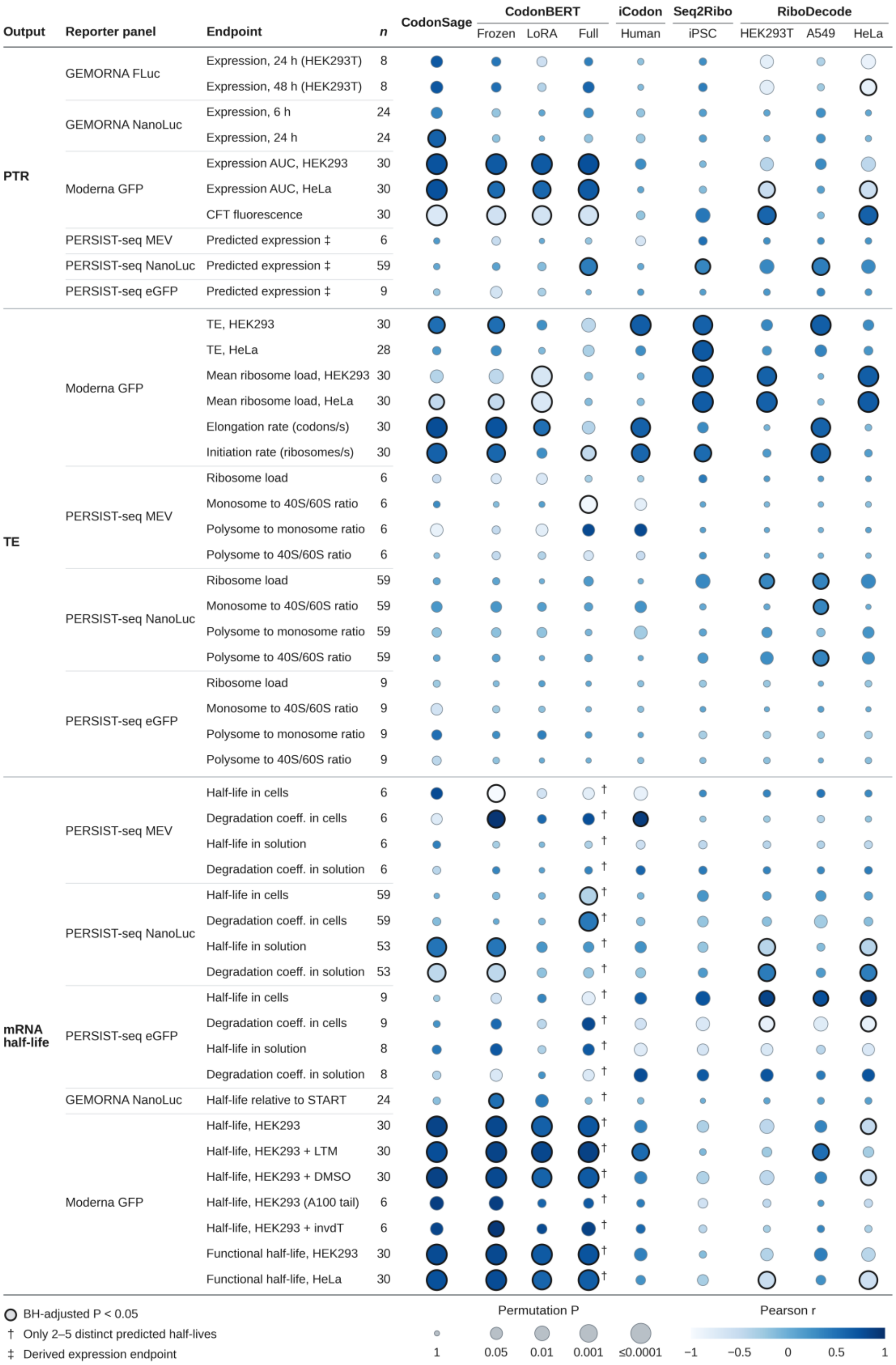

**Supplementary Table 1. Loss weights used to train CodonSage.**

| Parameter | Loss component | Value |
| --- | --- | --- |
| $\lambda_{\mathrm{MSE}}$ | Mean squared error | 0.45 |
| $\lambda_{\mathrm{pair}}$ | Pairwise ranking | 0.40 |
| $\lambda_{\mathrm{align}}$ | Position-wise alignment | 0.30 |
| $\lambda_{\mathrm{orth}}$ | Shared–private orthogonality | 1.00 |
| $\lambda_{\mathrm{con}}$ | Sequence-level contrastive learning | 0.06 |
| $\lambda_{\mathrm{rec}}$ | Self- and cross-reconstruction | 0.10 |
| $\lambda_{\mathrm{var,pos}}$ | Within-sequence variance | 0.20 |
| $\lambda_{\mathrm{var,seq}}$ | Across-sequence variance | 2.00 |
| $\lambda_{\mathrm{erank}}$ | Effective rank regularization | 0.15 |

**Supplementary Fig. S3. Checkpoint selection for CodonSage**

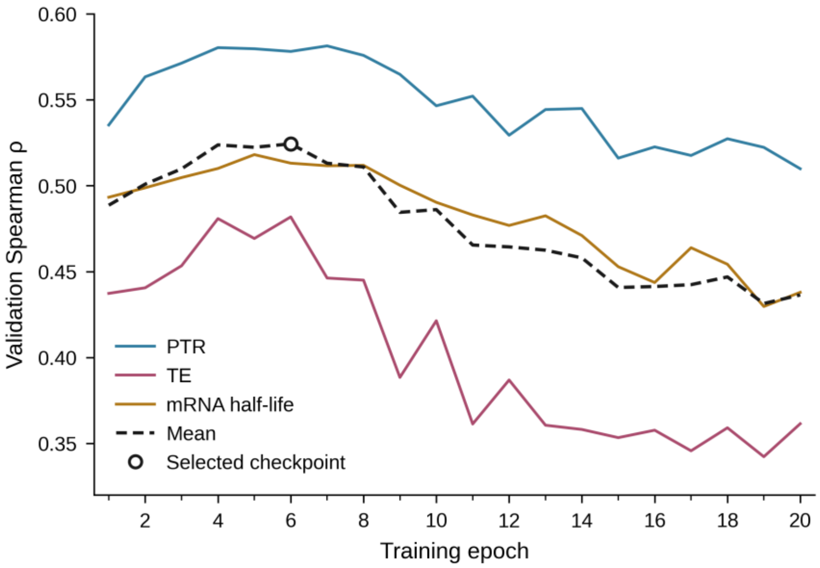

**Supplementary Fig. S4. Validation performance of CodonSage and its ablated variants.**
Lines show the mean validation Spearman’s ρ across the three tasks at each epoch. Open circles indicate the checkpoints selected for both internal and external evaluations.

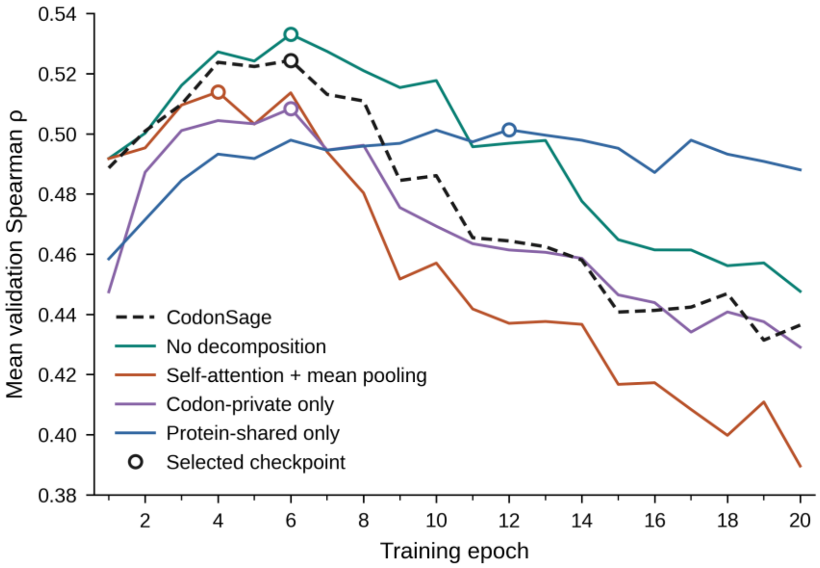
